# Area of Habitat maps for threatened and Near Threatened trees

**DOI:** 10.64898/2026.12.11.773274

**Authors:** O. Salako, R. Hills, S.P. Bachman, L. Mair, F.A. Ridley, E. Beech, M.C. Rivers, M.J.M. Brown

## Abstract

Area of habitat (AOH) maps, representing the habitat available to a species, are increasingly being used to guide conservation prioritisation and decision-making. Existing methods to produce AOH maps require species’ distribution maps (typically from the IUCN Red List) to be in polygon format, which are then constrained to species’ elevation range and habitat type. Most tree species assessed on the IUCN Red List have distribution maps represented by occurrence records (points), preventing these species from being included in AOH workflows and subsequent conservation outputs. Here, we adapt existing methods to present a novel AOH workflow for tree species that includes a) creating ‘pseudorange’ polygons from points, which can then be used in AOH generation and b) a new tree-specific translation between remotely sensed land cover and habitat type. We produce and validate AOH maps for all threatened and Near Threatened tree species with available distribution data (13,828 species). Our novel method and resulting AOH maps will allow tree species to be better represented in conservation prioritisation and analyses.

## Introduction

Knowledge of species’ geographic distributions is crucial for conservation; geographic data underpin IUCN Red List assessments^1^, spatial prioritisation^2^ and the vast majority of metrics and indicators in the Kunming-Montreal Global Biodiversity Framework^3^. Increasingly, area of habitat (AOH^4^) maps are guiding conservation monitoring and decision-making^5,6^, including estimation of upper bounds of range sizes in IUCN Red List assessments^7^, underpinning the Species Threat Abatement and Restoration (STAR) metric^8^, the Species Habitat Index^9^, and LIFE metric^10^. Comprehensive maps of AOH have now been produced for all mammals, birds, amphibians and reptiles^11–13^, with standardised workflows in place for all terrestrial, freshwater and marine vertebrates^14–17^. However, most plants are excluded from AOH workflows and—by extension—the conservation analyses, syntheses and decisions that are derived from them (e.g. ^8,10,18^).

The calculation of AOH is conceptually straightforward^4^: the known range of a species (typically published as part of its IUCN Red List assessment) is constrained to its elevation range and habitat type (using remotely sensed land cover products, primarily Copernicus Global Land Cover (CGLS)^19^. However, for plants, there are two major obstacles that have thus far inhibited large-scale AOH mapping. The first obstacle to AOH generation for many plant species is that where most vertebrates have an expert-verified range polygon (though not all^20^), in an IUCN Red List context, plants are typically mapped using occurrence records (points) derived from herbarium specimens or other observations. This means that, to generate a species’ AOH, points must first be converted to a polygon that is broadly comparable to range polygons available for other groups. Here, we use ‘pseudorange’ to refer to this intermediate stage: a map comprising one or more polygons that is analogous in scale, resolution and error to an expert-verified range polygon. Importantly, the pseudorange is only used when generating AOH from point maps and is not as a standalone map of a species’ distribution. Various methods have been proposed or used to convert points to pseudorange polygons (including hull-based, minimum spanning tree, spatial interpolation, and species distribution modelling [SDM] approaches; Table S1) with no consensus on what is the ‘correct’ approach^21^. The second obstacle is that existing translations of land cover products to terrestrial IUCN habitat classes have been empirically derived from vertebrate data, and their applicability to trees—or indeed, plants more broadly—remains untested.

Comprehensive IUCN Red List assessments, undertaken through the Global Tree Assessment^22,23^, provide both the opportunity and incentive to overcome the challenges surrounding pseudorange generation and crosswalk specificity, enabling the production of AOH maps for use in conservation analyses, synthesis and decision making. Here, we develop solutions to these challenges and produce validated AOH maps for threatened (Critically Endangered, Endangered or Vulnerable) and Near Threatened tree species. By identifying, applying and empirically testing six principles of pseudorange generation, we also present a standardised, evidence-based workflow to generate pseudorange polygons from points (which can then be fed into a standardised cross-taxon AOH pipeline), and a new, tree-specific crosswalk between land cover and habitat type.

## Results

We produced area of habitat (AOH) maps for 13,828 threatened (Critically Endangered, Endangered or Vulnerable) and Near Threatened tree species (Figs 1-2; *<NB: AOH maps to be made publicly available from the Red List website at such time as this work is accepted for publication>*). Of these, 12,851 (92.9%) were mapped from occurrence points, using generated pseudoranges, with the remaining 977 (7.1%) mapped from range polygons.

**Fig. 1.**
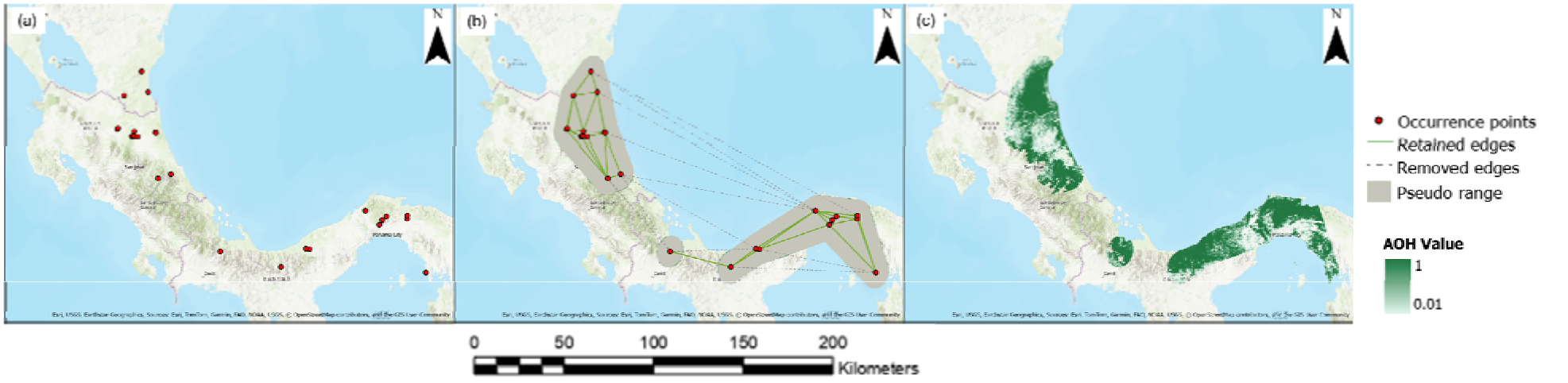
Example of AOH production for Randia mira, from points (a) to Delaunay triangulation and pseudorange (b) and to AOH (c). The maximum interpoint distance for R. mira is 692 km, the discontinuity distance used to construct the alpha hull (b; shown in grey) was 138.4 km. The IUCN Red List assessment for R. mira records an upper elevation limit of 1,200 m, lower elevation of 10 m and a habitat type of ‘Forest’; panel (c) shows the area within the pseudorange with suitable elevation and habitat type.

**Fig. 2.**
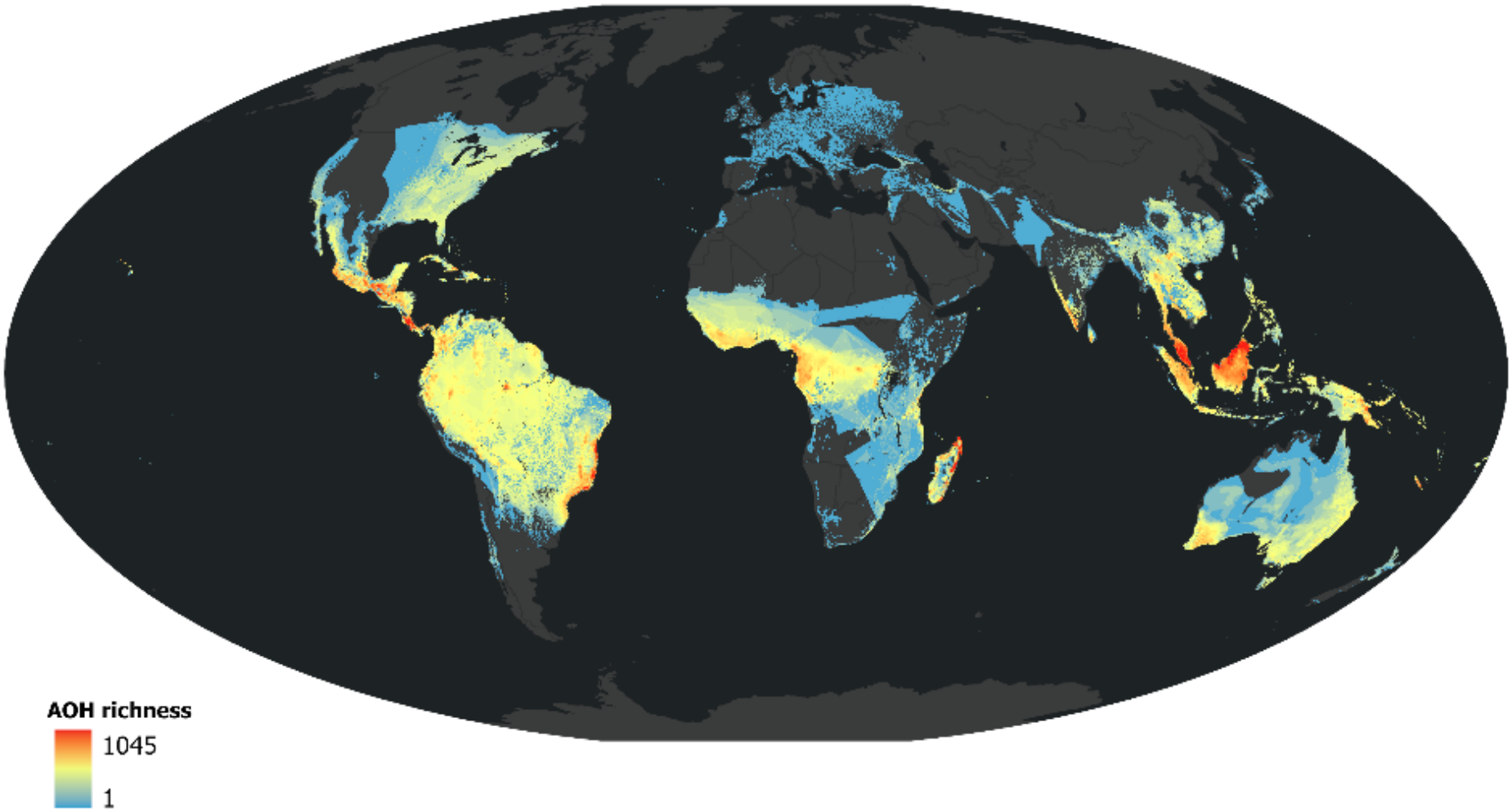
Area of habitat-derived estimated species richness of threatened and Near Threatened tree species on the IUCN Red List (13,828 species). Dark grey areas denote areas that have not been identified as AOH for any threatened or Near Threatened tree species (noting that AOH was not mapped for data sensitive, unassessed and species without spatial data).

### Ranges and pseudoranges

We identified six principles (Table 1) that should be considered when selecting a method for large-scale generation of pseudorange polygons (for trees as well as other groups) and found that only alpha hulls met all six requirements (Table S2; Figs S1-2).

**Table 1.** Principles of robust pseudorange generation from occurrence records (points)

|  |  |
|---|---|
| **1** | The proposed method should be transparent, reproducible and scalable to any number of species. It should not require parameter decisions or modifications to be made at the level of individual species, and should be wholly deterministic, producing identical pseudoranges from identical occurrence datasets. |
| **2** | Most threatened tree species are represented by very few occurrence records (e.g., 1,294 threatened and Near Threatened tree species are known from only a single occurrence record, and 5,224 species from <5) so the proposed method must be applicable to any species with one or more points. |
| **3** | The pseudorange should include all occurrence records (i.e., pseudoranges should have a ‘point prevalence’ of 1; see *Methods*). While algorithmic exclusion of outlying records is common in other contexts, the exclusion of a vouchered record—which was reviewed and verified during assessment (e.g. Fig S2)—represents an error of omission and should be avoided. |
| **4** | Pseudoranges should be allowed to be disjunct or non-convex, to avoid gross commission errors. Plants typically only occupy a fraction of their total known extent<sup>24–26</sup> and “*disjunctions are evident in the distribution of almost every species of plant*”<sup>27</sup>, with subpopulations sometimes separated by tens or hundreds of kilometres<sup>28</sup>. |
| **5** | Neither the proposed method nor any of its parameters should be dependent on sampling density (within the known extent of a species). Sampling densities are notoriously heterogeneous, both between and within species, and this heterogeneity is frequently so extreme that it cannot be mitigated by thinning or downsampling (e.g. Fig. S2). Moreover, sampling density is correlated with range size (with lower sampling densities for widespread species; Fig. S3); because of this, average distances between points should not be used to inform parameters during pseudorange generation. Importantly, parameters *can* however be derived from the maximum interpoint distance (= longest axis of known extent), which provides a metric of scale that is robust to heterogeneous sampling density<sup>29,30</sup>. |
| **6** | The proposed method should allow independent parameterisation of external (beyond the known extent of a species) and internal (within the known extent) range expansion. For example, a minimum convex polygon has infinite internal range expansion (all areas within the extent of a species are included in the pseudorange), where external range expansion comes from adding a buffer (which can be of any distance) to the polygon. Conversely, a point buffer approach does not distinguish between internal and external range expansion; all points receive a circular buffer. |

Of the 12,868 species for which we generated pseudoranges,1,292 (10.0%) were based on only a single occurrence (pseudorange thus comprised the minimum 5 km buffer), 560 (4.4%) were severely fragmented (alpha hull not generated; pseudorange comprised buffered points), and the remaining 11,016 (85.6%) were generated using buffered alpha hulls (Fig 1; see Methods for details).

Pseudorange area ranged from 78.4 km^2^ to 21,849,881 km^2^ with a median of 5,927 km^2^ and a mean of 40,639 km^2^ (Fig. S4). In comparison, range polygons had a median area of 1,511 km^2^ (slightly smaller than pseudoranges) and a mean area of 67,009 km^2^, with range polygons typically used for both highly restricted (e.g. *Meiogyne kanthanensis, Sorbus pseudomeinichii)* and very widespread (e.g. *Cedrela odorata, Fraxinus excelsior)* species.

### Tree-specific crosswalk

We used occurrence records for 1,993 threatened, Near Threatened and Least Concern habitat specialists (species with only one major habitat type listed in their IUCN Red List assessment) to construct a translation table (crosswalk) between IUCN habitat types and CGLS land cover classes^19^ using a permutation approach (see *Methods*). We identified 43 more-frequent-than-expected associations between IUCN habitats and CGLS land cover classes, where observed occurrence count exceeded the upper 95% interval of the randomised distributions (Fig 3). Every land cover class was associated with at least one habitat type and vice-versa (Fig 3). Of the significant positive associations we identified, 18 were shared with the terrestrial habitat-land cover crosswalk developed by Lumbierres et al., while 25 were additional associations (see Table S3 for comparison).

**Fig 3.**
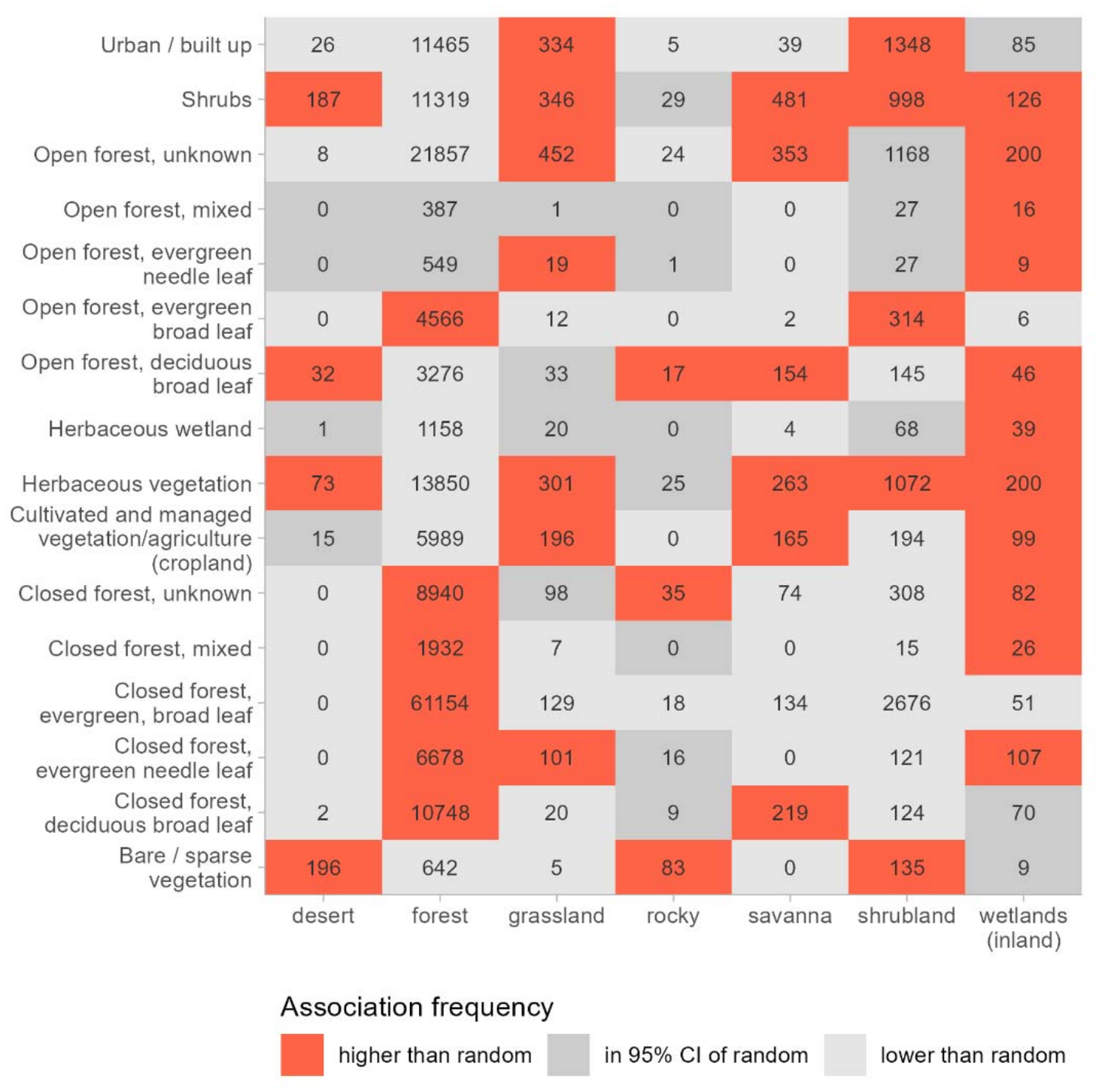
Empirically calibrated crosswalk between IUCN habitat types (horizontal) and Copernicus Global Land Cover (CGLS-LC100) classes (vertical). Bright red denotes statistically significant positive associations used to map suitable habitat types.

### Adjustments to AOH maps

For most species (13,351 species, 96.6%), we mapped AOH by constraining a species’ range or pseudorange to suitable habitat and elevation range (from their IUCN Red List assessment^4^). However, for some species, this resulted in little or no AOH within their range or pseudorange, because of e.g., imperfect elevation data or habitat coding in their assessment. For such species, we adjusted AOH maps by removing either the elevation or land cover filter (following ^11,14,17^; see *Methods* for adjustment criteria); we adjusted the AOH maps for 477 species (150 were constrained using elevation only and 327 were constrained using land cover only).

### Validation of AOH maps

To validate AOH maps produced from pseudoranges, we used point prevalence (proportion of points for which ≥1 of the nearest four grid cells was suitable habitat), map prevalence (proportion of the range or pseudorange identified as suitable habitat) and the difference between point and map prevalence. The mean point prevalence was 0.88 (median: 1; IQR: 0.83-1), and the mean map prevalence was 0.52 (median: 0.53; IQR 0.31-0.75). Point prevalence was higher than map prevalence for 12,236 species (95%; Fig 4), indicating species for which the AOH captured a greater proportion of occurrences than expected under random allocation of suitable habitat within the mapped range (i.e. map accuracy >0^17^). There were 549 species that had lower point than map prevalences; 267 of these had fewer than five occurrence records so were sensitive to the exclusion of individual points.

**Fig 4.**
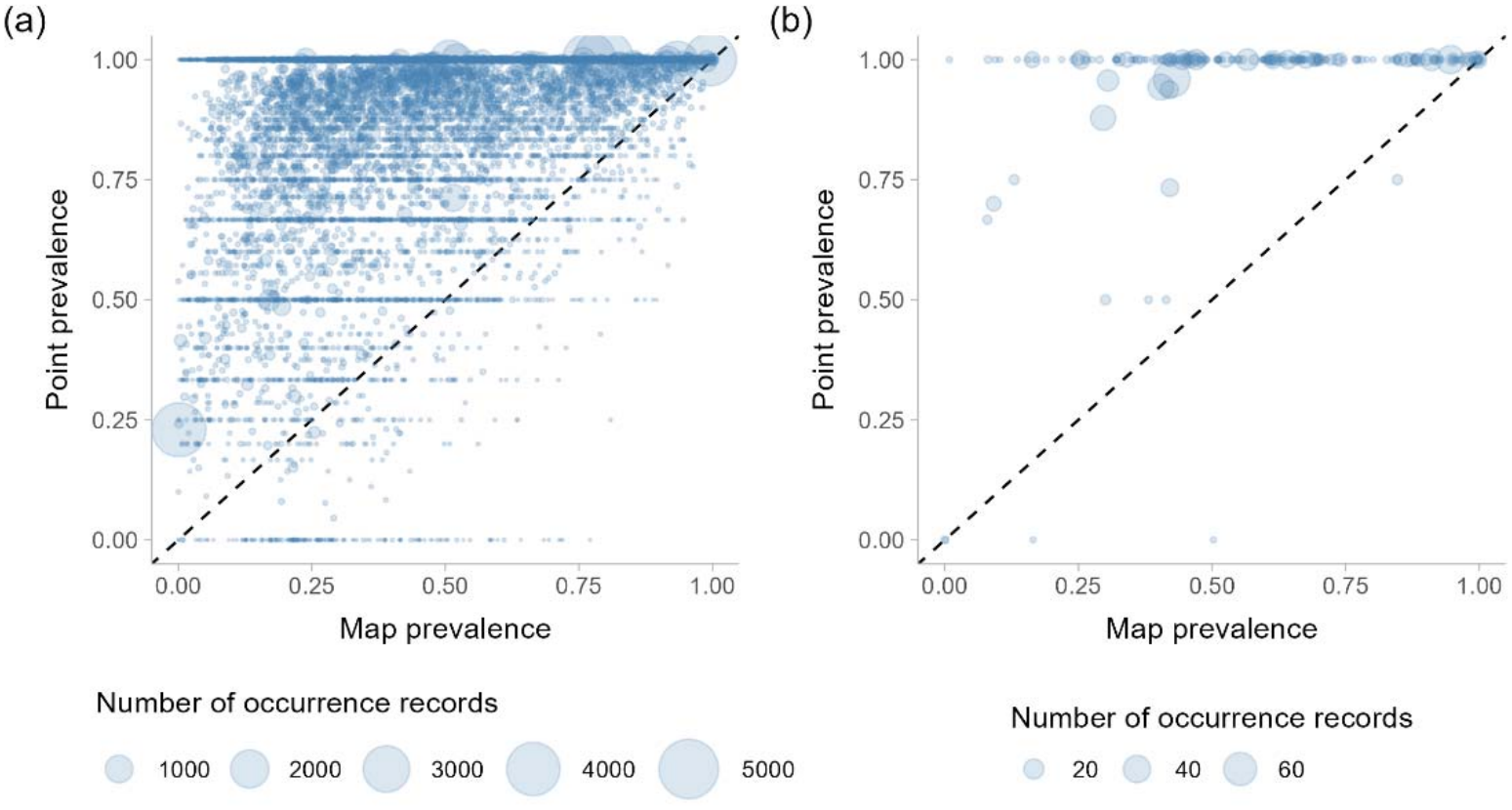
Point and map prevalences for (a) point-derived AOH maps (pseudoranges, n=12,857) and (b) polygon-derived AOH maps (n=251; only includes species with recent occurrence records). Point size denotes the number of points used to calculate point prevalence for each species. Points above the dashed line indicate a better-than-random proportion of occurrences falling within the mapped AOH.

We also compared AOH point and map prevalence between those species that were used to construct the habitat-land cover crosswalk and those that were not (i.e. species with >2 habitats or no post-2015 records). The crosswalk performed well regardless of whether species were used in the calibration or not; species used in the calibration (1,993 spp.) had a mean point prevalence of 0.87 (median: 0.97; Q1-Q3: 0.83-1) and a mean map prevalence of 0.48 (median: 0.47; Q1-Q3: 0.29-0.68). Species not used in the calibration (10,858 species) had a mean point prevalence of 0.88 (median: 1, Q1-Q3: 0.83-1; same interquartile range as species used in calibration) and a mean map prevalence of 0.54 (median: 0.53; Q1-Q3: 0.32-0.76).

To validate AOH maps for species with range polygons following the method used by Lumbierres et al.^11^, we used occurrence records that were more recent than—and therefore independent of— records used for the species’ IUCN Red List assessment (additional records obtained from the Global Biodiversity Information Facility; see *Methods*). Recent records were available for 251 species, of which 180 species (represented by 1,137 occurrence records), had records within their range polygons. For the remaining 71 species, all occurrence records fell outside their mapped range. Point prevalence was higher than map prevalence for 176 *species* and 165 species had point prevalences >0.95, while only four species (*Sorbus atrata* [number of independent points = 1], *Eucalyptus eudesmioides* [n=1], *Eucalyptus patens* [n=1], and *Eucalyptus infera* [n=4]) had lower point than map prevalences.

## Discussion

Here, we present the first area of habitat (AOH) maps for all threatened and Near Threatened tree species with available distribution data on the IUCN Red List. In doing so, we also present an expert-reviewed, data-driven approach to constructing pseudoranges from occurrence records, a tree-specific empirical crosswalk between land cover and habitat type, and a novel crosswalk calibration approach that is suited to data with extreme habitat and land cover class imbalances (e.g. extremely forest-skewed, as in our data; Fig. S5).

Our point and map prevalences were broadly similar to those reported for terrestrial vertebrates^20,11^, suggesting that our tree-specific methodological adaptations are comparable to previously published groups. Our high median point prevalence suggests higher commission than omission errors in line with Ridley et al.^17^, possibly reflecting our conservative approach to AOH adjustment, but also a reflection of the sessility and longevity of trees.

The AOH maps and methodology developed here support conservation prioritisation at scales from local to global, and feed into biodiversity metrics and initiatives such as the Species Threat Abatement and Restoration (STAR) metric^8^, which quantifies where conservation actions have the potential to reduce species extinction risk, LIFE metric^10^ which estimates the impact of land cover change on species extinction risk, and identifying Key Biodiversity Areas^31^. These maps can also be used for other analyses e.g. to evaluate and identify gaps in protected area coverage for threatened trees (following Warudkar *et al.*^6^) or in combination with sea-level projections to assess potential habitat loss and identify refugia for coastal and island tree species, building on the approach applied to terrestrial vertebrates by Jiang et al.^32^.

Our AOH maps represent the best currently available knowledge at this scale (i.e., global distributions of all threatened and Near Threatened tree species). As noted by others^4,11^, range maps and—by extension—AOH maps are imperfect representations of species’ distributions, and this is no different for trees (e.g. species’ true ranges are unlikely to follow the straight lines sometimes created by the alpha hull method). It is also plausible that different spatial resolutions or alternative land cover products^33^ could produce AOH maps that are closer to species’ true distributions; here we chose to follow the standardised AOH pipeline^13^ as far as possible to ensure that our AOH maps are compatible with those of other taxonomic groups (for use in e.g. STAR). Moreover—as with AOH maps for other groups—we envisage that this work is the first iteration of a dynamic dataset, with species’ AOH maps updated via ongoing reassessment of tree species by the IUCN SSC Global Tree Specialist Group and others. Given the increasing usage and importance of AOH maps for conservation^8,10^, it is vital that tree species’ AOH is mapped now, so that trees are better represented in conservation prioritisation and analyses. Importantly, the AOH maps here are based on current (2019) land cover data^19^; this was a choice we made to ensure compatibility with AOH maps for other groups, but care should be taken when using our maps for inference in areas experiencing rapid land cover change.

Although we have focused here on trees, including the creation of a tree-specific crosswalk, much of this work can be applied to other taxonomic groups. The principles of pseudorange generation are equally applicable to all plants (or other groups mapped using occurrence points), for example, so while the thresholds for interpolation and buffer distances may need to be re-examined when generating pseudoranges for other groups, the overarching alpha hull method is directly transferable. Similarly, we expect that our approach to empirical calibration of the habitat-land-use crosswalk can be used for other groups, allowing a standardised approach to crosswalks without the need for a single cross-taxon crosswalk table.

Global conservation has long been constrained by the gaps in plant diversity data and the challenges of integrating different data types into existing systems. By combining comprehensive assessments of tree species with our AOH maps, we show that these data can be brought together to unlock more representative assessments of global biodiversity.

## Methods

### Data sources & preparation

We used species taxonomy, spatial data (occurrence points and range polygons, where available), habitat associations and elevational limits from the IUCN Red List of Threatened Species (version 2025-2^34^) for all assessed trees (i.e. species with the growth forms: Tree - large, Tree - size unknown, Tree - small and Succulent tree). We excluded species for which maps were not publicly available via the IUCN Red List (including data sensitive species), and for AOH generation, we included only species assessed as Near Threatened (NT), Vulnerable (VU), Endangered (EN) and Critically Endangered (CR), including species flagged as Possibly Extinct or Possibly Extinct in the Wild (15,976 species total). Of these, 12,935 species had occurrence points and 3,041 had range polygons (including species with both points and range polygons, for which points were ignored).

We filtered species occurrence records and available range polygons using the IUCN Presence and Origin attributes. We retained records with Presence code ‘Extant’ or ‘Probably Extant’, as well as ‘Possibly Extinct’ records for CR(PE) and CR(PEW) species. We retained records with Origin code ‘Native’, ‘Reintroduced’ or ‘Assisted Colonisation’, following Ridley *et al*.^17^. We excluded range polygons that were generalised by assessors (e.g. to protect the precise locations of sensitive species or due to a lack of point-georeferenced occurrences), also following Ridley *et al.*^17^. We removed occurrence records flagged as geographic centroids, biodiversity institutions or duplicate coordinates within species using the *CoordinateCleaner* package^35^ in R^36^. We also excluded species only inhabiting ‘artificial terrestrial’, ‘marine intertidal’ and ‘marine coastal supratidal’ habitats, as these habitat types were not mapped (see *Empirical crosswalk calibration*). This step resulted in the exclusion of 2,050 species with spatial data that was not suitable for area of habitat (AOH) mapping, and 79 with unmapped habitat types, leaving 13,847 species (12,868 with point maps, 979 with polygon maps; Fig 5).

**Fig 5.**
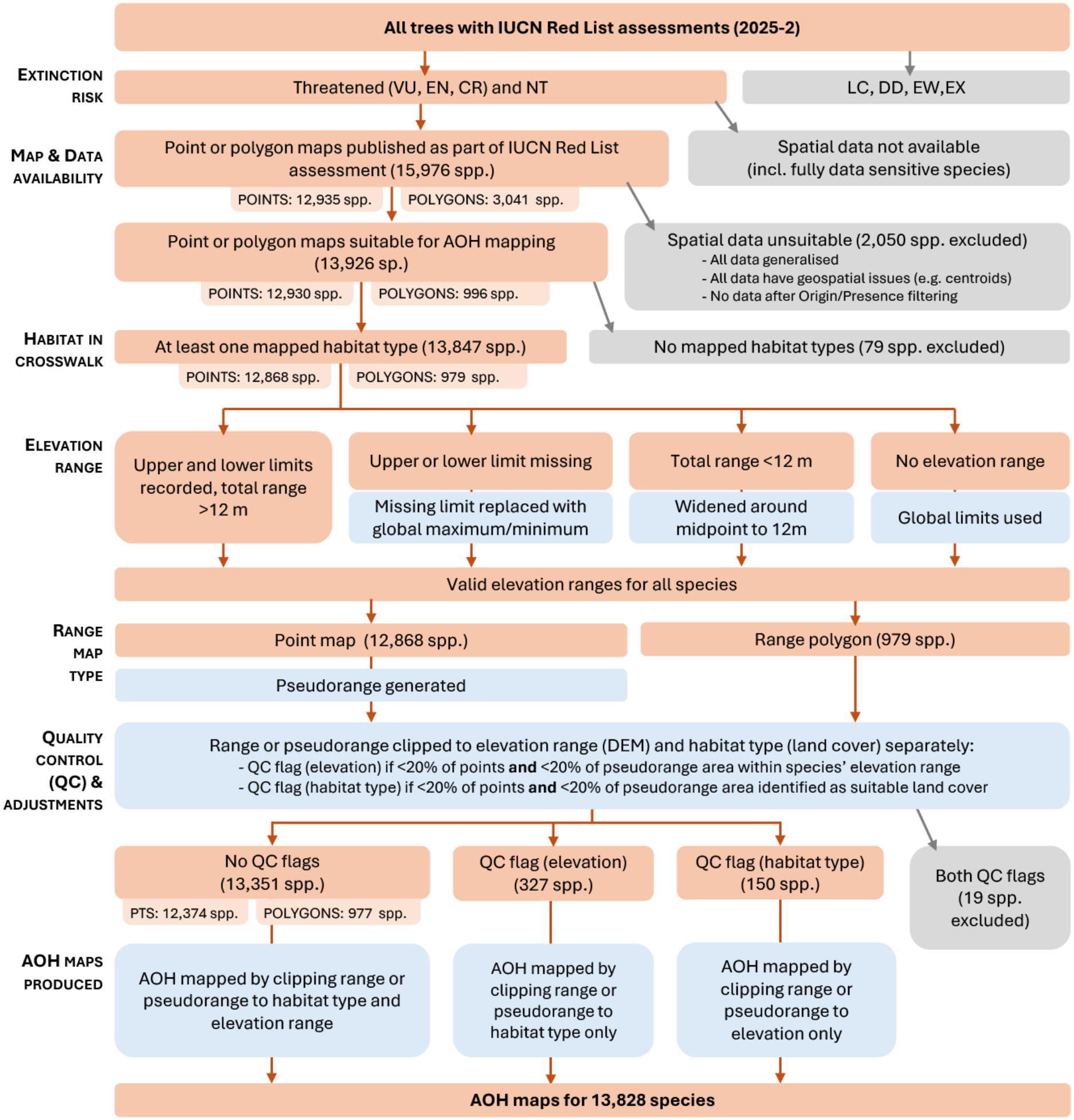
Overview of AOH map production, showing number of species at each step.

We obtained elevation data from the Forest-And Buildings-removed Copernicus Digital Elevation Model (FABDEM^37^). Elevation limits (from IUCN Red List assessments) were available and valid for 9,890 species (76.5%). Where species were missing either upper or lower elevation limits, or where elevation limits were invalid (e.g. lower > upper), these were replaced with the global minimum (-427 m) and maximum (8,736 m), respectively, from FABDEM. For 664 species with elevation ranges <12m, the limits were widened around the midpoint to 12 m (e.g. a range of 1,000-1,004 m was adjusted to 996-1,008 m; following Ridley *et al.*^17^).

We obtained land cover data from the Copernicus Global Land Service Land Cover product (CGLS-LC100, version 3.01, 2019 epoch^19^), which provides global land-cover information at a nominal spatial resolution of 100 m. Following the approach of Ridley *et al.*^17^, we reclassified the discrete landcover classification with 23 classes into separate binary rasters for each land cover class, with values of 1 indicating the presence of the corresponding class and 0 indicating its absence. We reprojected these binary rasters from WGS84 to the Mollweide equal area coordinate system and aligned them to a disaggregated FABDEM/STAR template (approximately 99.3 m resolution) using nearest neighbour resampling. We then aggregated the aligned rasters to the original approximately 1 km FABDEM grid, producing fractional estimates (0-1) of the amount of each cell occupied by each land cover class.

Land cover data were missing for some small islands (e.g. Seychelles) and narrow coastal areas, resulting in incomplete land cover information for 70 threatened tree species. In addition to these coverage gaps, coastal and island grid cells may contain both terrestrial and marine areas. To account for this, we used a recently developed fractional inland mask^38^ to quantify the terrestrial fraction of each 1 km grid cell for small islands and around coastlines.

### Pseudorange generation

For species with point occurrence records instead of range polygons (12,868 spp.), we generated pseudoranges using the alpha hull method proscribed by the IUCN (Fig S1b): creating the Delaunay triangulation, removing edges longer than a certain threshold (the ‘discontinuity distance’; see below) and adding a circular buffer to the union of the points and remaining triangles.

The concavity of an alpha hull is defined by its discontinuity distance, with smaller discontinuity distances resulting in more concave hulls (Fig S1c). In many alpha hull implementations, the discontinuity distance is controlled by an ‘α’ parameter (e.g. IUCN guidelines^7^ , where the discontinuity distance is the product of a user-defined value of α and the average interpoint distance). As identified above, the average interpoint distance is sensitive to sampling density, so, following consultation with members of the IUCN SSC Global Tree Specialist Group (GTSG), we set each species’ discontinuity distance to one fifth of its maximum interpoint distance. We also used a variable buffer distance; based on expert input from members of the GTSG we set the buffer size for each species at 40% of its discontinuity distance, capped at a minimum of 5 km (slightly larger than the 1.8 km buffer used in amphibian assessments^39^) and a maximum of 25 km. For species recorded as severely fragmented in the IUCN Red List assessment, we did not construct an alpha hull as these species are defined as having isolated subpopulations^7^; the pseudorange instead comprised the buffered points only.

We used geodesic distances to calculate the maximum interpoint distance, then reprojected points to azimuthal equidistant projections centred on the mean coordinates for triangulation and buffering. We then transformed all pseudoranges to WGS84 and used the st_wrap_dateline() from the sf R package^40^ to merge polygons crossing the international dateline (+180°), then reprojected them to Mollweide (to align with elevation and land cover rasters).

### Empirical crosswalk calibration

Producing spatially explicit estimates of AOH requires species habitat to be linked to environmental information, particularly land cover and elevation^4^. Habitat associations recorded in IUCN Red List assessments use the IUCN Habitat Classification Scheme, which describes the major (level 1) habitat types in which a taxon occurs (Habitats Classification Scheme Version 3.1; https://www.iucnredlist.org/resources/classification-schemes). A translation between the habitats assigned to the species and land cover classes in CGLS-LC100 is therefore required for AOH mapping.

Different approaches have been developed to make this translation spatially explicit^15,41^. Jung *et al.*^41^ used a decision tree approach to map IUCN terrestrial habitat types globally by combining land cover, land use and climate environmental datasets. With a logistic regression approach, Lumbierres *et al.*^15^ developed a data driven translation using occurrence records for 6,989 terrestrial vertebrate species including birds, mammals, amphibians and reptiles. As both previous translations were calibrated using vertebrate data, we developed a tree-specific crosswalk, empirically derived from occurrence records of tree species.

To maximise the amount of data available for crosswalk calibration, we combined the occurrences for Least Concern, Near Threatened, and threatened species (IUCN Red List version 2025-2^34^). We restricted calibration to specialist species i.e. species with only one major habitat type, and to occurrence records collected between 2015 and 2025, because recent records are more likely to be georeferenced using Global Position System and they provide greater spatial precision than older/historical records^42^.

Restricting analysis to recent occurrence records also minimises any temporal mismatch between the 2015-2025 occurrence records and the 2019 land cover baseline. A total of 182,152 occurrence records representing 9,989 species were available from 2015-2025. Of these, we excluded 778 records (representing 21 species) because they were associated with ‘artificial terrestrial’, ‘marine intertidal’ and ‘marine coastal supratidal’ habitats, and 2,176 records (representing 851 species) associated with land cover classes ‘no data’, ‘snow and ice’, ‘permanent water bodies’, and ‘open sea’. We also removed records in the sea (399 species, 1361 points) for crosswalk calibration, but retained these records for AOH generation to avoid overcleaning as a result of discrepancies between coastal shapefiles^35,43^.

There were severe imbalances in the dataset used to calibrate our crosswalk, with forest IUCN habitat specialist species accounting for 91.4% of points. Of 112 total possible pairwise associations (land cover class /IUCN habitat), ‘Closed Forest, broad leaf evergreen’/forest comprised 34.1% of all occurrences (Fig. S5).

Given these imbalances in our dataset, we used a non-parametric, permutation-based approach to identify habitat land cover associations that occurred more frequently than expected by chance. Land cover classes were randomly permuted among occurrence records 9,999 times while habitat groups remained fixed. This generated a null distribution for each habitat land cover combination (Fig S6), which was compared to the corresponding observed frequency. We retained associations where the observed number of records exceeded the upper 97.5^th^ percentile of its null distribution (i.e. where the association was significantly more frequent than expected by chance).

To assess the robustness of the crosswalk to spatial variation in land cover assignment, we conducted a sensitivity analysis, where instead of using the land cover classes of the exact pixel for each specialist record, we assigned a modal buffer of 200 m around each record. The permutation was repeated and the results were similar to the exact pixel analysis, though with fewer associations (Fig. S7).

### AOH mapping

Following the standard AOH mapping approach described by Brooks et al.^4^, we mapped species AOH maps by clipping their range polygons (979 spp.) or pseudoranges (12,868 spp.) to areas with suitable habitat and within species’ recorded elevation ranges.

Using our calibrated crosswalk (Fig 3) to translate land cover to habitat type, we created a global raster for each IUCN major habitat type. For each species, we clipped the global rasters for suitable habitat types to the species range or pseudorange; cells with at least one suitable habitat type were assigned a binary habitat suitability of 1; cells not overlapping a suitable habitat type were assigned a habitat suitability of 0. We did the same for elevation, clipping the global elevation rasters (maximum and minimum elevation within each cell) to the species range or pseudorange using a Mollweide equal-area grid, and assigning a binary elevation suitability of 1 where the species elevational range overlapped the cell’s elevation range (i.e. species upper limit ≥ cell minimum and species lower limit ≤ cell maximum). We then clipped the range or pseudorange to cells with both suitable habitat type and suitable elevation; this comprised the species’ AOH map.

For some species, this approach resulted in very little (or no) AOH being identified, or a large proportion of points falling outside the mapped AOH. Following the general approach of other groups^11,17^, we adjusted AOH maps where this was the case (Fig 5). For each species, we calculated the proportion of points within each species’ elevation range and habitat type (analogous to point prevalence; see *AOH validation*), and the proportion of each species pseudorange within its elevation range and habitat type (analogous to map prevalence; see *AOH validation*). Species were flagged with quality control (QC) issues if both measures were below 20% for either elevation or habitat type. For example, if only 10% of a species’ pseudorange was identified as suitable elevation and only 10% of its points were in its recorded elevation range, it was flagged as having a QC issue for elevation. For species with elevation QC flags, AOH was mapped by clipping the range or pseudorange to by land cover only; for species with habitat type QC flags, AOH was mapped by clipping the range or pseudorange to by elevation only; species with both elevation and habitat type flags were excluded (19 spp.).

### AOH Validation

Following published prevalence-based assessment approaches to AOH validation^14,17^, we assessed AOH maps created with the pseudorange using both point and map prevalence. We calculated point prevalence as the proportion of species occurrence records with suitability values (i.e. >0), determined using bilinear interpolation of the four nearest raster cells. We calculated map prevalence as the proportion of suitable habitat within each species’ mapped geographical range. The difference between point and map prevalence is the map accuracy; a positive accuracy value indicates that suitable habitat captured a greater proportion of observed occurrences than expected under random allocation of suitable habitat within the mapped range.

For AOH maps derived from range polygons only (979 species), we validated the AOH maps following a similar method to Ridley et al.^17^. We obtained occurrence records from the Global Biodiversity Information Facility (GBIF), and records were restricted to preserved specimens (PRESERVED_SPECIMEN) with occurrence status recorded as present, valid geographic coordinates, no geospatial issues flagged by GBIF (‘hasGeospatialIssue= FALSE’) and reported coordinate uncertainty of ≤300 m. Only records collected after the year in which the corresponding range polygons were compiled (*yrcompiled*) were retained. Within-range AOH point prevalence, map prevalence and validation accuracy were calculated using the prevalence approach described above, with point prevalence restricted to independent occurrence records within the range polygon.

