## Supplementary Information for "Area of Habitat maps for threatened and Near Threatened trees"

Salako et al.

### Supplementary Information available:

Table S1. Approaches to generating pseudorange polygons from occurrence records (points).

Table S2. Pseudorange generation method scorecard

Fig. S1 Alpha hull algorithms and parameters

Fig. S2 Occurrence records for *Pterocarpus erinaceus*, showing both extreme heterogeneity in sampling density and several outlying records.

Fig. S3 Relationship between range size and sampling density

Fig S4. Discontinuity distance, range and pseudorange distributions

Table S3. Comparison to vertebrate-calibrated crosswalk

Fig. S5 Imbalances in land cover and habitat type dataset

Fig S6. Null expectation for each habitat type-land cover association (split over two pages)

Fig. S7 Crosswalk calibrated with modal land cover

**Table S1. Approaches to generating pseudorange polygons from occurrence points.**

|  | Methods | Parameters | Examples |
| --- | --- | --- | --- |
| 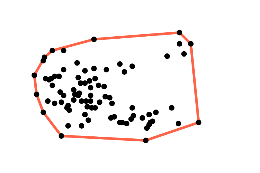 | Minimum convex polygon (aka convex hull) | Buffer width (can be 0) | Luo et al. ^1^: Dipterocarpaceae  Roach et al. ^2^: Amphibians  Mair et al. ^3^: Brazilian endemic plants; STAR |
| 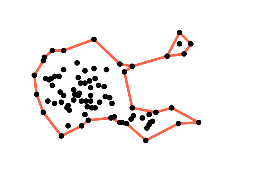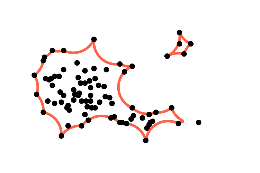 | Alpha hull (aka concave hull; including alpha shapes) | Choice of algorithm (see Fig S1),  alpha parameter (concavity; discontinuity distance); buffer width (can be 0) | IUCN ^4^: Red List assessment guidance; discontinuity distance a multiple (α) of the average line length (suggested α value: 2)  Meyer et al. ^5^: ‘rangebuilder’ R package; α parameter dynamically set to smallest value that retained a single polygon (a priori identification of disjunct ranges)  Paz et al. ^6^: Trees (60,000 spp.) using ‘rangebuilder’ R package ^5^  Valencia-Rodríguez et al. ^7^: Fish; multiple α values |
| 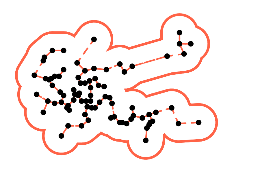 | Rapoport’s mean propinquity (minimum spanning tree; MST)  *MST shown by red dotted line* | Maximum branch length, buffer width (cannot be 0) | Langley et al. ^8^: branch and buffer lengths derived from mean branch length of MST |
| 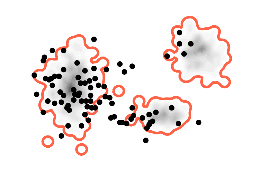 | Species Distribution Model  *Modelled suitability (continuous) shown in grey* | Environmental predictors, algorithm, threshold suitability value | Maitner et al. ^9^: BIEN; species with >9 points only |
| 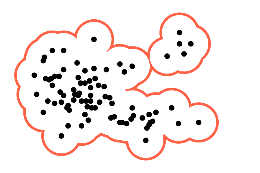 | Point buffer | Buffer width (cannot be 0) | Rivers et al. ^10^: buffer width 1/10th of maximum interpoint distance (i.e. longest axis of range)  Nic Lughadha et al. ^11^: buffer width equal to point precision value  Luo et al ^1^: buffer width uniform, 10km |
| 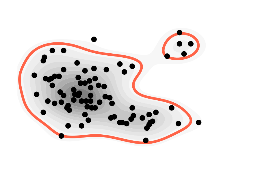 | Kernel density  *Point density (continuous) shown in grey* | Kernel, bandwidth, threshold value | Fleming & Calabrese ^12^: kernel density method for home and species ranges |
| 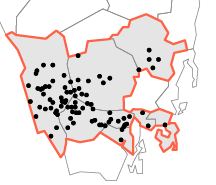 | Occupied polygons  (including grids)  *Dark grey lines show area boundaries; occupied areas (≥1 point) with light grey fill* | Area choice: can be gridded (requiring choice of grid size), administrative, ecological (e.g. ^13^), or any well-known text (WKT). | Nania et al. ^14^: Insects; distributions mapped to state/province level  Nic Lughadha et al. ^11^: Vascular plants; WKT used if coordinates unavailable.  Mair et al. ^3^: STAR; Norwegian threatened and near threatened plants; distributions mapped to county-level |

**Table S2. Pseudorange generation method scorecard**

|  | MCP | Alpha hull | Point buffer | SDM | Kernel density | Rapoport (MST) |
| --- | --- | --- | --- | --- | --- | --- |
| 1. Uniform or automated parameter selection | ✓ | ✓ | ✓ | ⮾ | ✓ | ✓ |
| 2. Suitable for species with <5 unique points | ✓* | ✓* | ✓ | ⮾ | ✓* | ✓* |
| 3. Pseudorange point prevalence of 1 | ✓ | ✓ | ✓ | ⮾ | ⮾ | ✓ |
| 4. Permits disjunct/non-convex pseudoranges | ⮾ | ✓ | ✓ | ✓ | ✓ | ✓ |
| 5. Minimal effects of sampling density | ✓ | ✓^†^ | ⮾ | ✓ | ⮾ | ⮾ |
| 6. Independent internal and external range expansion | ✓ | ✓ | ⮾ | ✓ | ⮾ | ⮾ |
| Overall | **⮾** | **✓** | **⮾** | **⮾** | **⮾** | **⮾** |
| *equivalent to point buffer at very low numbers of points  ^†^if density-independent parameters are used (noting that default values are typically density-dependent) | | | | | | |

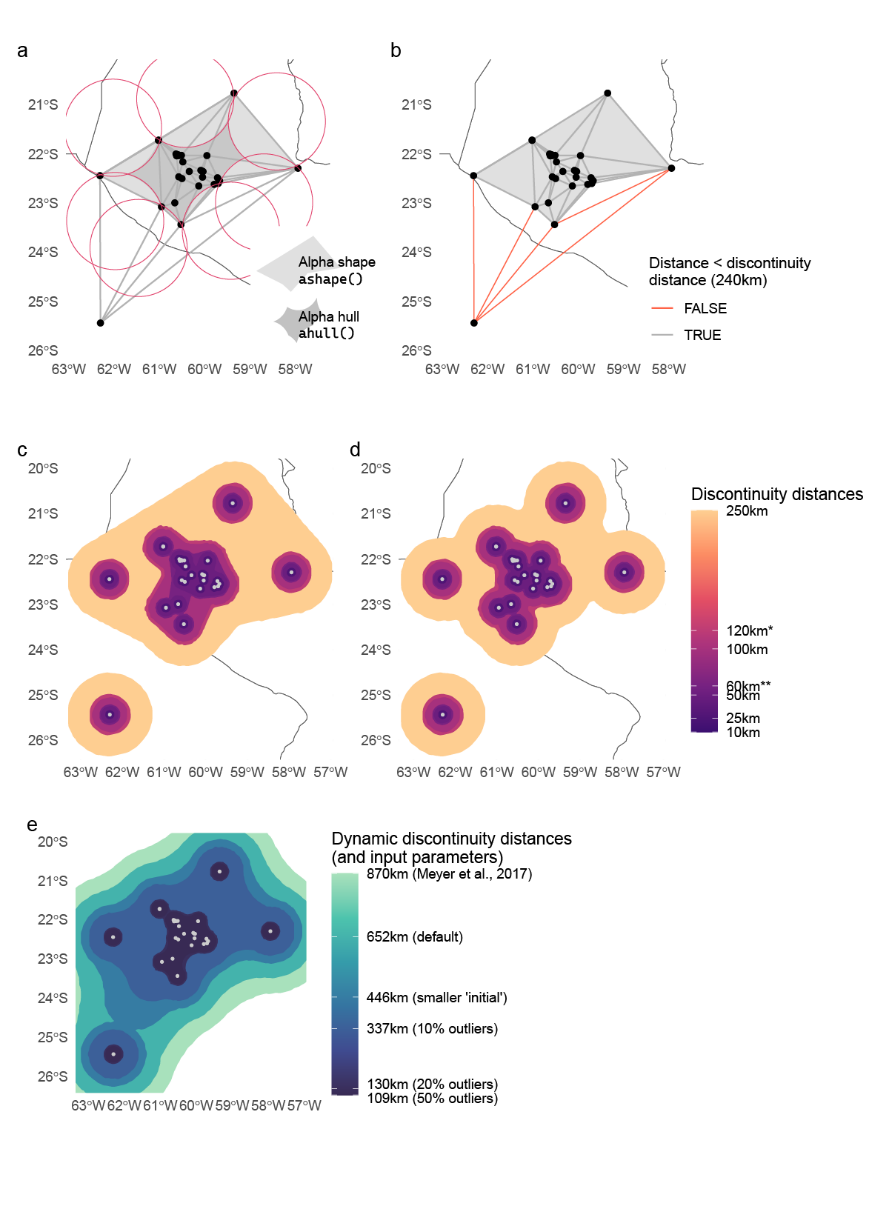

**Figure S1.** Differences in alpha hull algorithms (a-b) and parameters (c-e). While all common algorithms are based on the Delaunay triangulation, the ‘alphahull’ R package (a) uses circumcircles of radius alpha (shown in pink) to remove areas from the convex hull, whereas the recommended IUCN approach (b) uses the length of the edges in the Delaunay triangulation, removing edges longer than the discontinuity distance. In addition, the alphahull package can be used to generate straight-sided ‘alpha shapes’ (lighter grey) or curved ‘alpha hulls’ (darker grey, bounded by circles). The effect of shape versus hull on the pseudorange is shown in panels c-d, with various discontinuity distances shown in both panels; *denotes the 1/5^th^ threshold used here (1/5^th^ of the maximum interpoint distance), ** denotes the 1/10^th^ threshold also explored. Panel e shows the outputs generated by the ‘getDynamicHull’ function from the ‘rangeBuilder’ R package; this function automatically determines the optimal discontinuity distance (as alpha) based on the permitted proportion of outliers. Note that ‘getDynamicHull’ generates a curved-edge hull. In panels c-e, alpha shapes/hulls are buffered by 40% of the discontinuity distance. All examples use point data for *Neltuma rojasiana*.

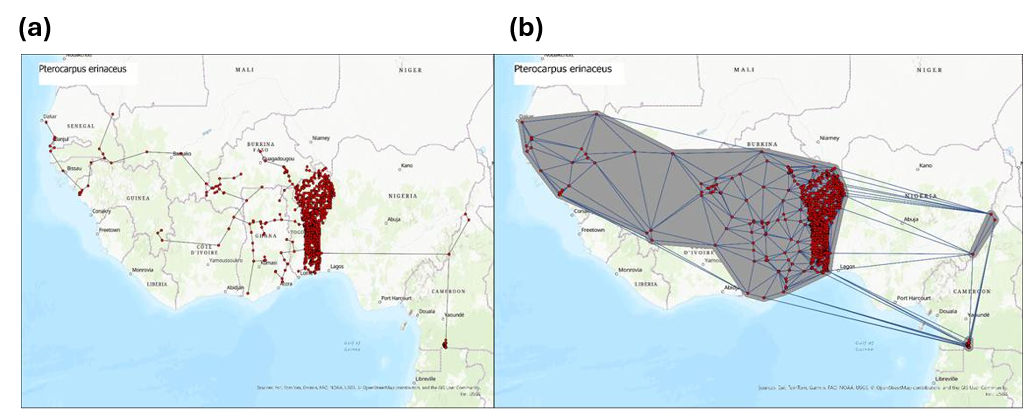

**Figure S2.** Occurrence records for *Pterocarpus erinaceus*, showing both extreme heterogeneity in sampling density and several outlying records. In panel (a) the minimum spanning tree (MST) has been overlaid (black lines joining points), which has a mean branch length of just 5.9km due to the extremely high sampling density in Benin. This means that although this is a very widespread species, deriving parameters from the mean interpoint distances/MST branch lengths would result in excessive ‘shrinkwrapping’ of the occurrence records, leading to likely omission errors in the pseudorange and AOH map. In panel (b), the maximum interpoint distance has been used to define the degree of internal range expansion (in this case, the discontinuity distance; grey area shows alpha hull), giving a more realistic pseudorange for areas with very low sampling density.

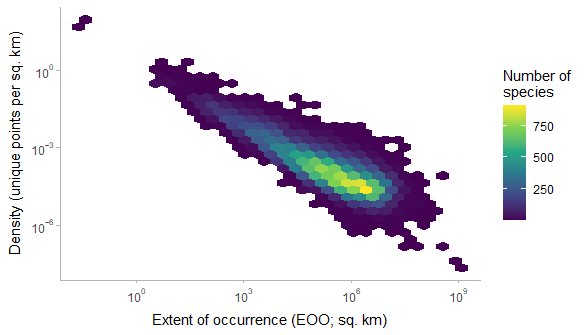

**Figure S3.** The relationship between range size (as extent of occurrence, km^2^) and sampling density (number of unique points per km^2^).

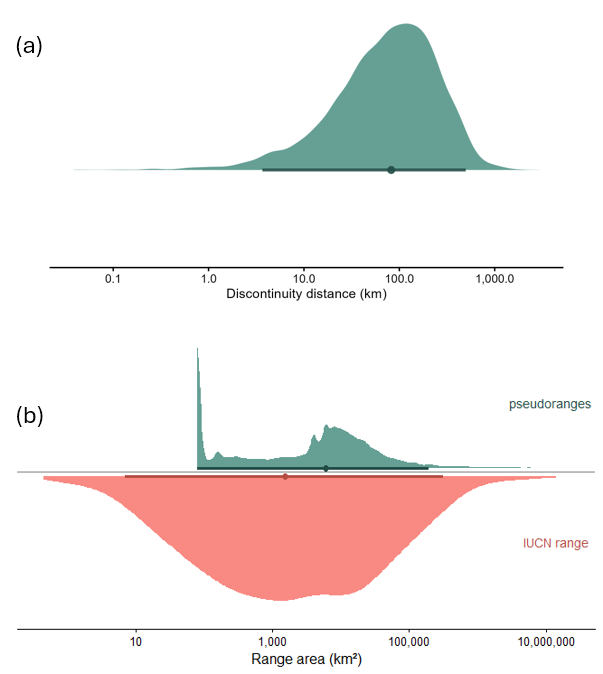

**Figure S4.** Distributions of discontinuity distances (a) and range/pseudorange areas (b) for threatened and Near Threatened trees. Points show median values; line intervals show 95% quantile intervals. Densities in (b) have been scaled to the same height; this does not reflect the relative frequency of ranges versus pseudoranges.

**Table S3.** Comparison between the crosswalk presented here and that of Lumbierres et al (^15,16^; calibrated using vertebrate data). Green cells (n=18) show associations included in both crosswalks; yellow cells (n=3) show associations present for vertebrates but not trees; blue cells (n=26) show associations present for trees but not vertebrates, white cells show associations not present in either crosswalk.

| **CGLS100** | **Label** | **Forest** | **Savanna** | **Shrubland** | **Grassland** | **Wetlands** | **Rocky areas** | **Desert** |
| --- | --- | --- | --- | --- | --- | --- | --- | --- |
| 20 | Shrubs | 0 | 1 | 1 | 1 | 1 | 1 | 1 |
| 30 | Herbaceous vegetation | 0 | 1 | 1 | 1 | 1 | 0 | 1 |
| 40 | Cultivated and managed vegetation, agriculture | 0 | 1 | 0 | 1 | 1 | 0 | 0 |
| 50 | Urban/builtup | 0 | 0 | 1 | 1 | 0 | 0 | 0 |
| 60 | Bare/sparse vegetation | 0 | 0 | 1 | 0 | 0 | 1 | 1 |
| 90 | Herbaceous wetland | 0 | 0 | 0 | 0 | 1 | 0 | 0 |
| 111 | Closed forest, evergreen needle leaf | 1 | 0 | 0 | 1 | 1 | 1 | 0 |
| 112 | Closed forest, evergreen broad leaf | 1 | 0 | 0 | 0 | 0 | 0 | 0 |
| 114 | Closed forest, deciduous broad leaf | 1 | 1 | 0 | 0 | 0 | 0 | 0 |
| 115 | Closed forest, mixed | 1 | 0 | 0 | 0 | 1 | 0 | 0 |
| 116 | Closed forest, unknown | 1 | 0 | 0 | 0 | 1 | 1 | 0 |
| 121 | Open forest, evergreen needle leaf | 0 | 0 | 0 | 1 | 1 | 0 | 0 |
| 122 | Open forest, evergreen broad leaf | 1 | 0 | 1 | 0 | 0 | 0 | 0 |
| 124 | Open forest, deciduous broad leaf | 0 | 1 | 0 | 0 | 1 | 1 | 1 |
| 125 | Open forest, mixed | 0 | 0 | 0 | 0 | 1 | 0 | 0 |
| 126 | Open forest, unknown | 0 | 1 | 0 | 1 | 1 | 0 | 0 |

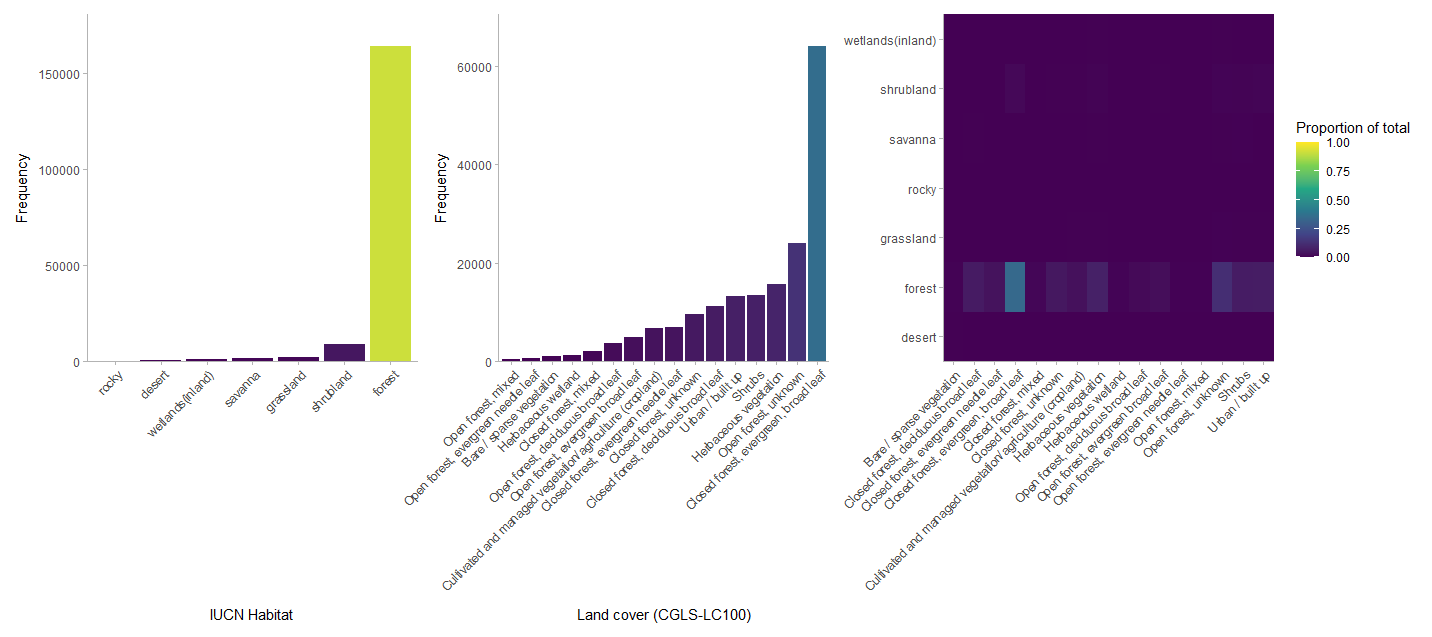

**Fig. S5** Imbalances in habitat and land cover data.

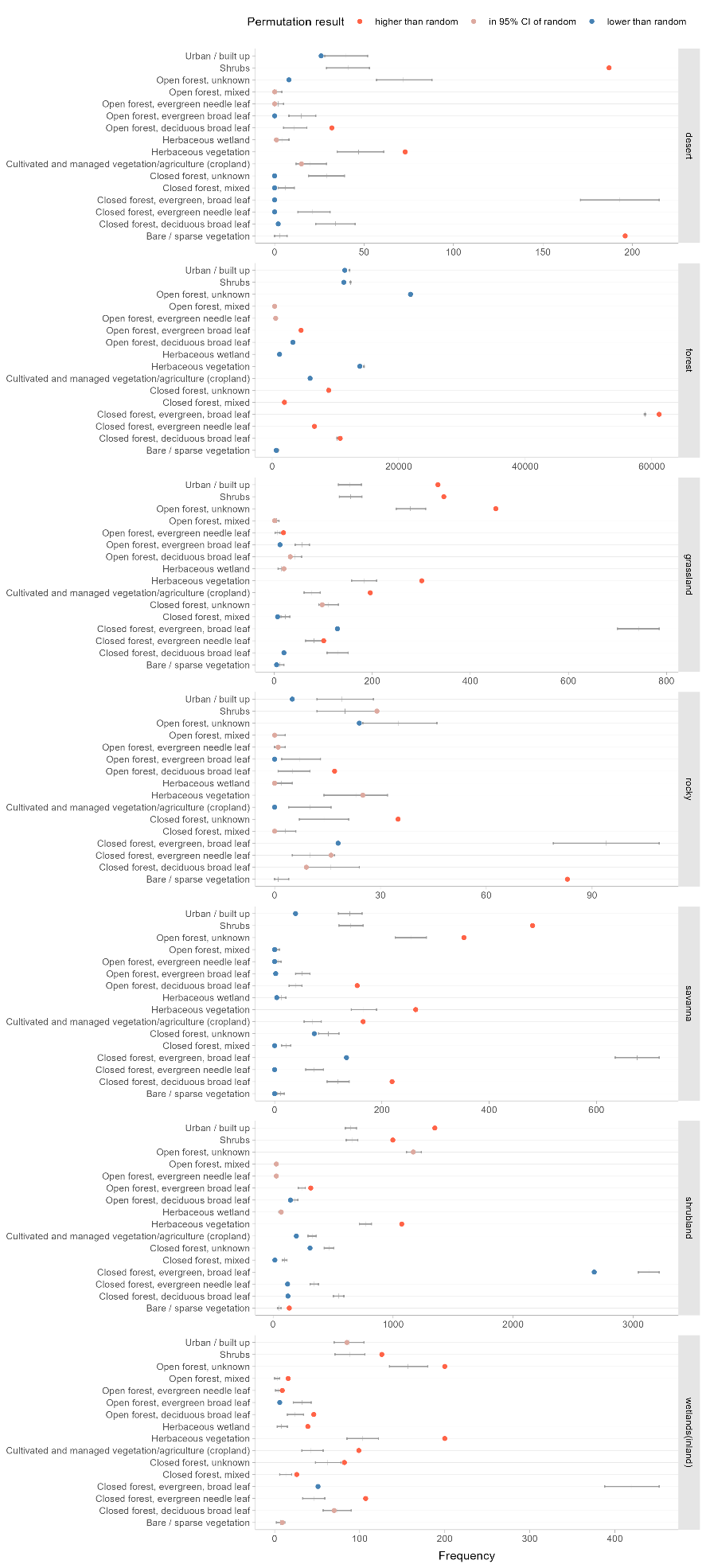

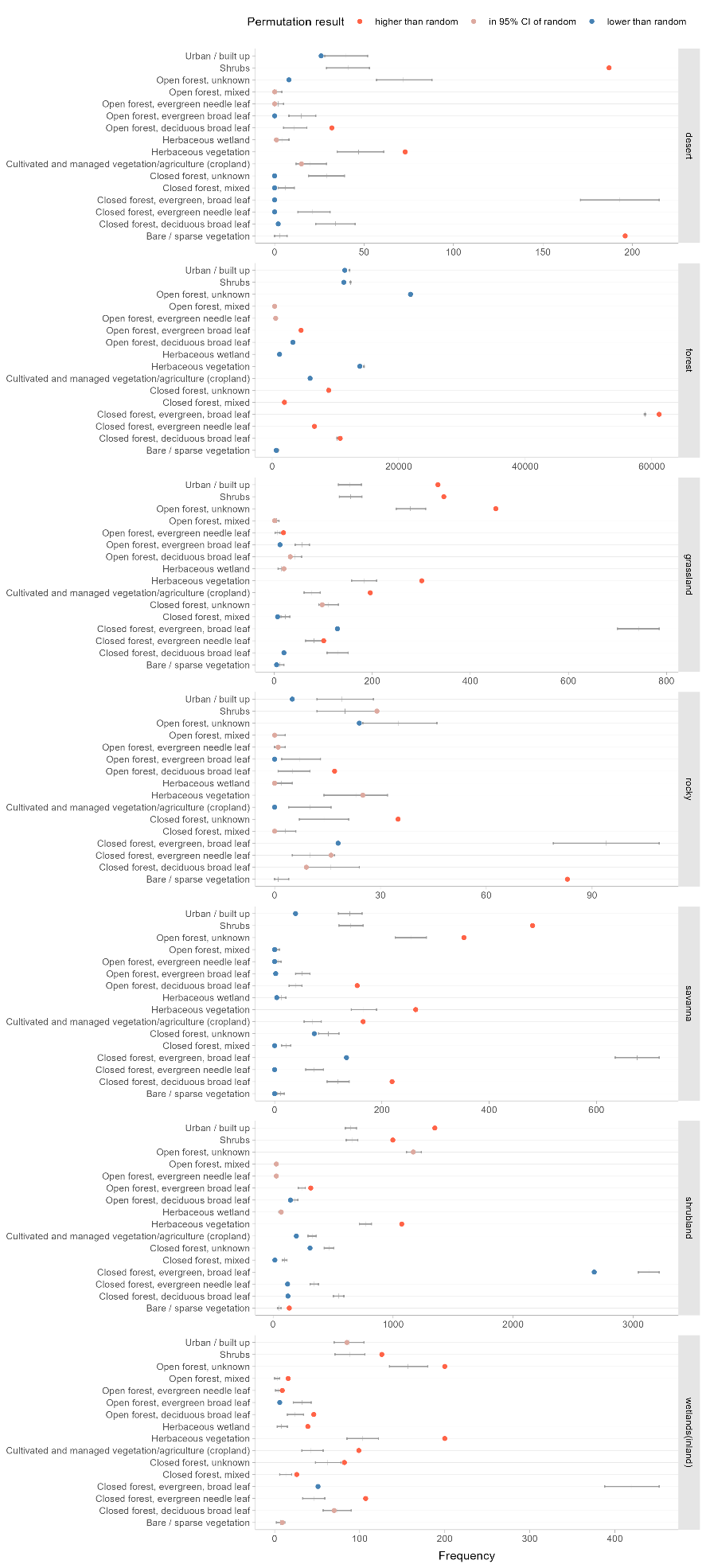
**Fig. S6a.** Observed (points) versus permutation-derived null distributions (grey intervals; 95% quantile interval of permuted frequencies) for each habitat-land cover pair (first four habitats; see Fig S6b for remaining three).
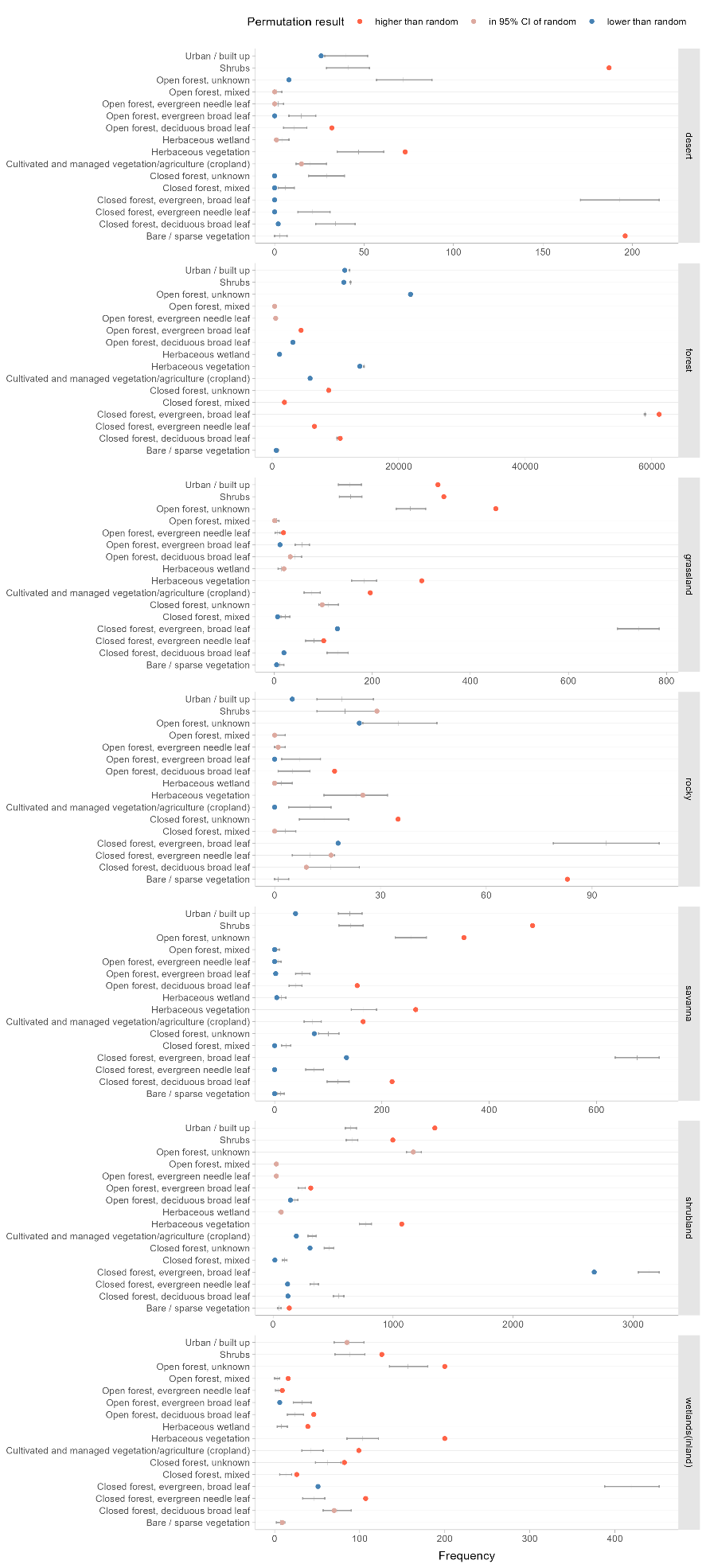

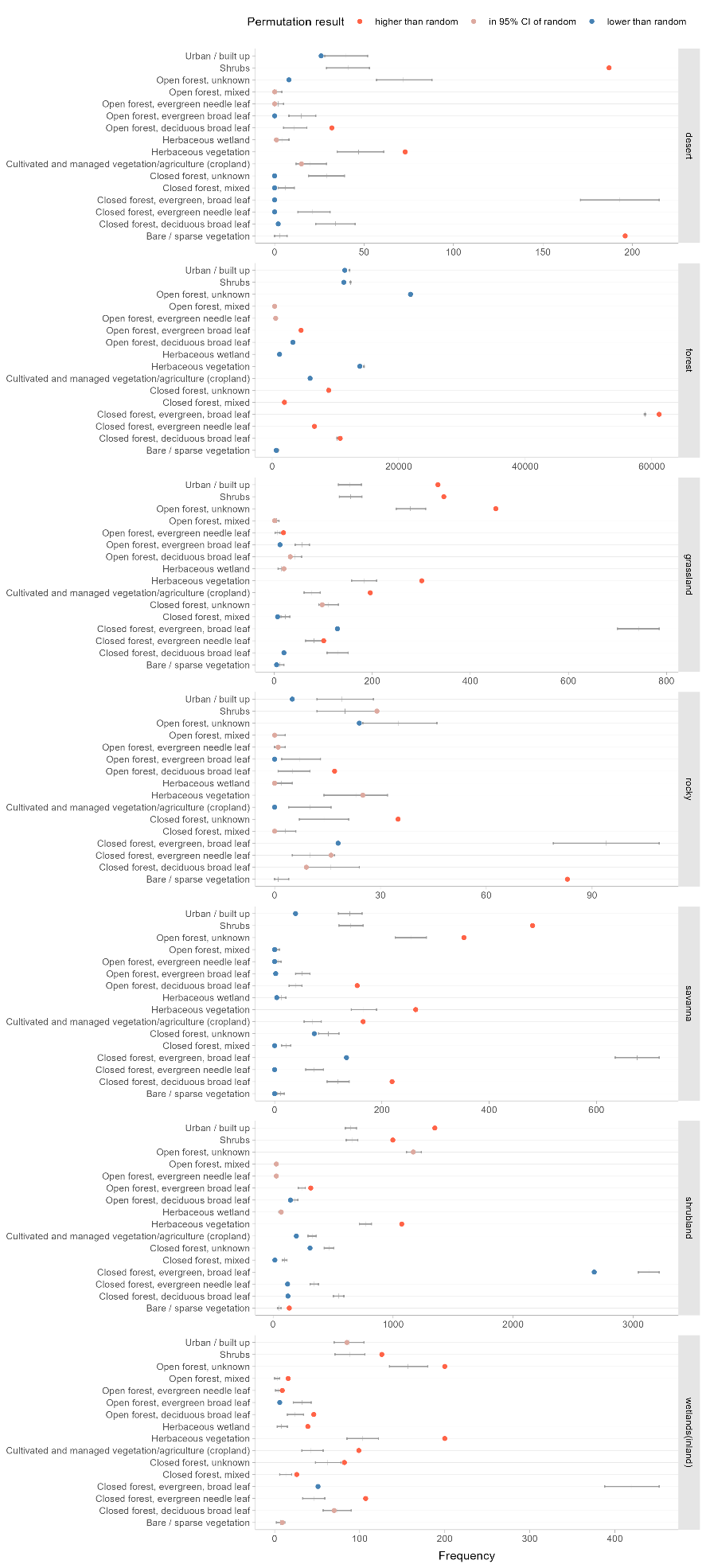

**Figure S6b.** Observed (points) versus permutation-derived null distributions (grey intervals; 95% quantile interval of permuted frequencies) for each habitat-land cover pair (last three habitats; see Fig S6a for first four).

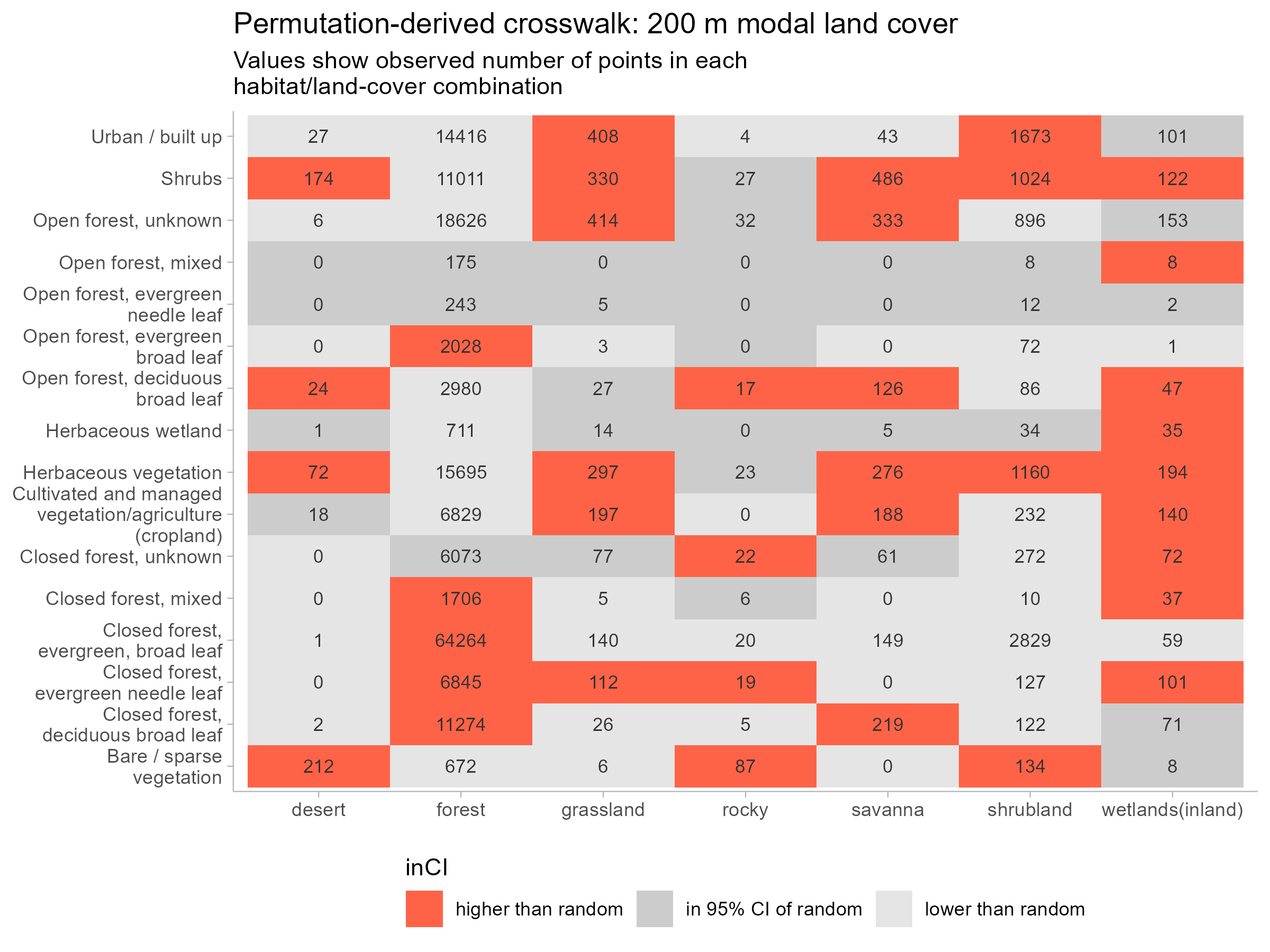

**Fig. S7.** Crosswalk derived from 200m modal land cover, rather than exact pixel cover. Values show the number of points in each habitat/land-cover combination.
